# Mechanistic characterization of a *Drosophila* model of renal tubule carcinoma

**DOI:** 10.64898/2026.12.09.772698

**Authors:** Shuai Zhang, Yurou Cao, Xu Yang, Qiufang Li, Bingpeng Liu, Ying Liu, Shing Joshua Shun Li, Fangying Yang, Jingwen Gao, Richard Binari, Yanhui Hu, Norbert Perrimon, Jun Xu

**Author notes:** co-first author (Shuai Zhang, Yurou Cao). Jun Xu; Norbert Perrimon. **Email:**;.

## Abstract

Renal tubule carcinoma, particularly renal clear cell carcinoma, is one of the most life-threatening malignancies affecting human health. Its pathogenesis is complex, and substantial gaps remain in identifying specific therapeutic targets. The Malpighian tubules of *Drosophila melanogaster* share substantial structural and functional homology with mammalian renal tubules and therefore provide a tractable model for studying renal tubule carcinoma. In this study, we established a *Drosophila* renal tubule carcinoma model and observed hallmark cancer cachexia phenotypes, including ascites, muscle wasting, dysregulated glucose and lipid metabolism, and systemic acidosis. Disruption of renal uric acid metabolism, together with tubular obstruction, led to the accumulation of uric acid and other metabolic wastes. Single-nucleus RNA sequencing revealed remodeling of functional cell types within the tumorous Malpighian tubules and altered expression of renal function-associated genes across distinct cell clusters. Notably, tumor cells in this model expressed a broad array of proteins that impaired both renal and distal organ function. In particular, we found that the secreted ligand Pvf2 is a key pathogenic driver as knockdown of Pvf2 in tumor-bearing flies significantly rescued multiple indices of renal function. In summary, we have established a *Drosophila* renal tubule carcinoma model that recapitulates key pathological features and used it to identify a series of potential target genes that ameliorate disease phenotypes. This model provides a powerful tool for future studies aimed at elucidating the pathogenesis of renal tubule carcinoma and its systemic consequences.

## Introduction

Kidney disease is a major threat to human health and was designated by the World Health Organization in 2025 as a high-priority non-communicable disease for global attention. Among kidney diseases, the incidence of renal cell carcinoma (RCC) has risen steadily, yet the early diagnostic rate remains below 30% (1). RCC is characterized by low screening rates, high recurrence rates, limited responsiveness to chemotherapy and radiotherapy, and an elevated risk of mortality (2–4). Renal cancers are currently classified into several major subtypes: clear cell RCC (ccRCC), papillary RCC (pRCC), chromophobe RCC (chRCC), and MiT family translocation RCC (5). Among these, ccRCC is the most common, accounting for approximately 70–80% of all renal cancer cases (6), and the vast majority of cases arise from inactivation of the von Hippel–Lindau (VHL) tumor suppressor gene. Loss of *VHL* function leads to the accumulation of hypoxia-inducible factors (HIFs), which activate multiple growth factor pathways, including VEGF and PDGF, and thereby promote angiogenesis, metabolic reprogramming, and tumor growth. Nuclear overexpression of YAP has been observed in patients with ccRCC, and subsequent studies have shown that loss of expression or promoter methylation of the Hippo pathway kinases LATS1/2 relieves YAP inhibition, leading to its nuclear translocation and hyperactivation, which drives malignant tumor proliferation (7). YAP also interacts with HIF-2α, a hypoxia pathway component induced by VHL loss, and the two jointly promote tumor growth. Collectively, elevated nuclear YAP activity is associated with tumor initiation and progression and is widely recognized as a tumor-promoting factor (8, 9).

Current models of renal cancer fall into several categories. Human renal cancer cell lines implanted into immunodeficient mice retain the genetic background and metabolic characteristics of human renal cancer and have been extended to organoid models; however, the requirement for immunodeficient hosts limits investigation of tumor–immune system interactions (10). Murine renal cancer cells (e.g., the RENCA line) injected into syngeneic mice circumvent the problem of immunodeficiency and provide a consistent genetic background (11, 12), yet they differ from human renal cancer in pathogenic mechanisms and metabolic pathways; for instance, VHL knockout alone does not induce renal cancer in mice (13) and requires concomitant mutations (14). Rabbit models are generally not used for genetic studies; instead, VX2 tumor tissue is implanted into the rabbit kidney, which serves as an effective model for radiological and surgical research (15). However, VX2 tumors are not bona fide primary RCC (16) and are therefore unsuitable for genetic studies of renal cancer or for dissecting the mechanisms of action of drugs. The excretory system of *Drosophila* is functionally and structurally analogous to the mammalian kidney and comprises the Malpighian tubules and nephrocytes (17). The Malpighian tubules resemble renal tubules and are primarily responsible for the excretion of metabolic waste, selective reabsorption, and secretion. Nephrocytes resemble glomeruli and primarily perform filtration(18). Beyond these functions, the Malpighian tubules filter water and organic metabolites, reabsorb fluid from the tubule lumen and the proximal hindgut, and act as an autonomous immune system (19–25). These functions depend on numerous genes and gene families that are homologous to those governing human nephron development and regulation (26). The application of single-cell technologies to the *Drosophila* kidney has provided a detailed view of gene expression. Three major cell types have been delineated on the basis of marker gene expression: principal cells, stellate cells, and stem cells, which mediate ion transport, water transport, and cell renewal, respectively. Xu et al. constructed a single-cell database of the *Drosophila* Malpighian tubules, systematically mapped distinct physiological functions to specific cell types, and, by comparing renal tissues from *Drosophila*, mice, and planarians, revealed the functional conservation of animal kidneys from an evolutionary perspective (27).

As a model organism, *Drosophila* has been used to establish cancer models in several major organs and has been widely employed to study tumorigenesis and inter-organ communication, with models established in the intestine, eye, and ovary (28–30). An intestinal tumor model was generated by expressing and activated form of the mammalian YAP homolog *yorkie* (*yki*) in *Drosophila* intestinal stem cells (29). This model has been widely used to investigate the pathogenesis of cancer cachexia and paraneoplastic effects on distal organs. Studies have shown that intestinal tumors produce the ligands vein (vn) and Pvf1, which trigger MEK-dependent tumor growth and host wasting, respectively (31). Intestinal tumors produce the ligands Upd3 and ImpL2, which promote tumor growth via JAK/STAT signaling activation and disrupt insulin responsiveness, leading to muscle and lipid loss, respectively (32). Intestinal tumors suppress the production of the antimicrobial peptide PGRP-SC2, increasing the intestinal bacterial load and inducing renal immune activation and abnormal uric acid metabolism, which ultimately causes death in flies (33). Intestinal tumors release the antidiuretic factor ITPF, which acts on the receptor TkR99D in Malpighian tubule epithelial cells to inhibit tubule fluid secretion; this mechanism is conserved in mammals (27). Intestinal tumors also oversecrete Pvf1, which activates Pvr/JNK/Jra signaling in Malpighian tubule principal cells and leads to renal dysfunction-associated paraneoplastic syndrome (34). Together, these studies demonstrate that the *Drosophila yki^act^* intestinal tumor model is a valuable system for investigating the pathogenesis of cancer cachexia.

To establish a simplified model for assessing renal cancer and to enable genetic screens that dissect pathogenic mechanisms and preventive strategies, we identified a series of Malpighian tubule-specific Gal4 lines based on our previously generated single-nucleus sequencing data from the *Drosophila* kidney. Building on this resource, we drove oncogene expression in Malpighian tubule cells using different Gal4 lines, with the aim of establishing a novel renal cancer model. Through screening, we found that a principal cell-specific Gal4 line, CG31272-Gal4, driving *yki^act^* expression successfully induced malignant proliferation of Malpighian tubule cells. This model faithfully recapitulates the phenotypes of renal cancer, including renal stone formation, severe abdominal ascites, and lethality. Moreover, we provide data on organismal metabolism and a single-nucleus atlas of the kidney from this model, offering comprehensive resources for a deeper understanding of the initiation and pathogenic mechanisms of renal cancer. Finally, through genetic screening, we found that renal tumor cells induce a cancer cachexia phenotype via the Pvf2-Pvr paracrine axis, and that reducing Pvf2 expression in renal tumors alleviates a subset of these cachexia-associated phenotypes. Our study thus provides a novel model for investigating the pathogenesis of renal tumors and for identifying new therapeutic targets.

## Results

### Modeling renal tubule carcinoma in *Drosophila*

To establish a renal carcinoma model in adult *Drosophila*, we used a temperature-sensitive UAS/Gal4-tubGal80^ts^ system to drive the oncogene *yki^act^* with Gal4 lines specifically expressed in distinct cell types (Fig. S1A) and evaluated tumor growth (Fig. 1A). Screening of candidate Gal4 lines, based on our previously generated single-nucleus atlas of the *Drosophila* kidney, revealed that driving *yki^act^* with stellate cell-specific (tsh-Gal4), main segment principal cell-specific (Uro-Gal4), or lower segment principal cell-specific (Alp4-Gal4) lines failed to stably induce tumors, renal stones, ascites, or cachexia phenotypes in the Malpighian tubules. In contrast, the principal cell-specific CG31272-Gal4 line driving *yki^act^* simultaneously elicited tumor formation, renal stone deposition, abdominal swelling, and systemic wasting (Fig. S1A, B). In the CG31272-Gal4 background, induction of *yki^act^* markedly thickened the Malpighian tubules, increased the esg-sfGFP-labeled cell population and enhanced stone-associated signals, further supporting the suitability of this Gal4 line for constructing a model that reproduces the pathological features of Malpighian tubule carcinoma (Fig. S1E; Fig. 1G).

**Figure 1.**
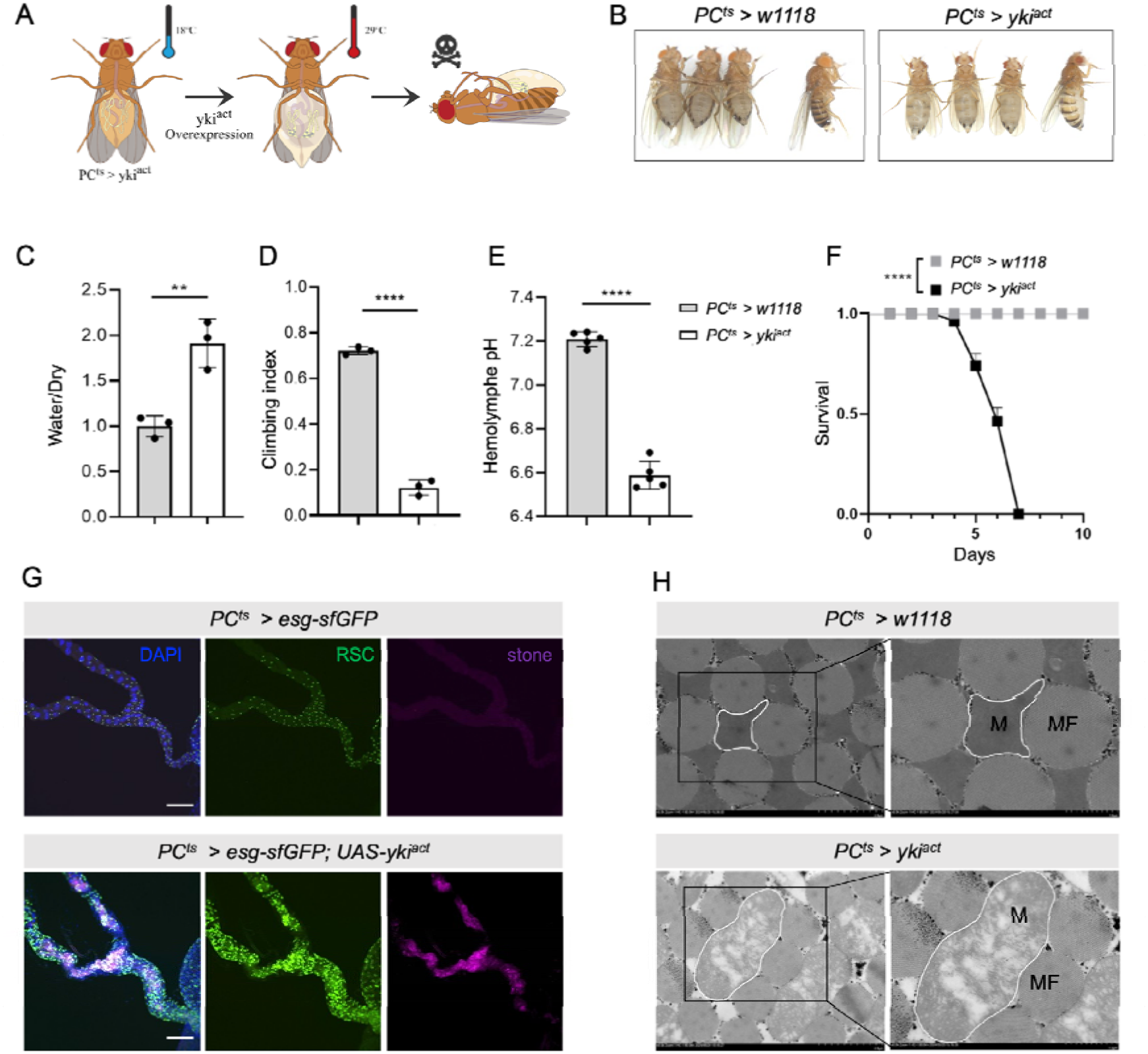
*Drosophila* model of renal cancer established by inducing ectopic expression of *yki^act^* in the principal cells of the Malpighian tubules. (A) Schematic of renal tubule carcinoma model generation. Tumors were induced by temporally controlled expression of the oncogene *yki^act^* in the principal cells of adult Malpighian tubules using the temperature-sensitive UAS/Gal4-Gal80^ts^ system (*tub-Gal80^ts^; CG31272-Gal4*, namely *PC^ts^*), ultimately leading to organismal lethality. (B and C). The fly renal tubule carcinoma model showed ascites (or bloating) phenotype, exhibited abdominal swelling and fluid accumulation. (D) Quantification of climbing defects. (E) Flies with renal tubule carcinoma exhibited systemic acidosis. (F) Renal tubule carcinoma dramatically shortened lifespan. (G) Stone formation was prevalent in the Malpighian tubules of flies with renal tubule carcinoma. Green indicates renal stem cells and far-red indicates kidney stones. (H) Electron micrograph showing a transverse section of indirect flight muscles. M, mitochondria; MF, muscle fiber. Data in C–E are presented as mean ± SD. ***P < 0.001 (Student’s t test). F, log-rank (Mantel–Cox) test. Transgenes were induced for 5 d (B–E, G, and H).

After induction of *yki^act^* expression, tumor-bearing adult flies exhibited pronounced abdominal distension and fluid accumulation, with a significantly elevated water-to-dry weight ratio relative to controls (Fig. 1B, C). Concurrently, tumor-bearing flies showed markedly impaired locomotor activity, as evidenced by a substantially reduced climbing index (Fig. 1D), and a decrease in hemolymph pH, suggestive of a systemic disruption of acid–base homeostasis (Fig. 1E). Survival analysis further demonstrated that malignant cell proliferation in the Malpighian tubules significantly shortened lifespan, with tumor-bearing flies dying rapidly after induction (Fig. 1F). Confocal imaging revealed enhanced kidney stone-associated signals and concomitant luminal structural abnormalities in the Malpighian tubules of the tumor model (Fig. 1G).

Beyond the local phenotypes in the Malpighian tubules, tumor-bearing flies also exhibited distal organ damage. Transmission electron microscopy of the thoracic indirect flight muscles revealed that, compared with controls, tumor-bearing flies had disrupted myofibril arrangement, together with swollen mitochondria and loosely organized internal cristae (Fig. 1H). These results indicate that aberrant activation of yki in Malpighian tubule principal cells not only induces malignant proliferation of tubule cells but also gives rise to systemic cancer-associated pathological phenotypes, including ascites, locomotor impairment, acidosis, stone formation, muscle damage, and shortened lifespan, demonstrating that the multi-organ functional decline associated with renal tubule carcinoma is successfully recapitulated.

### Dysregulated glucolipid metabolism in fly renal tubule carcinoma

Because the tumor model exhibits a typical cachexia phenotype, we further examined glucose and lipid metabolism in tumor-bearing flies. Assessments at 2, 4, and 6 days post-induction revealed that glucose levels declined early and then recovered to near-normal levels (Fig. 2A). Glycogen content decreased significantly from the early induction phase and remained persistently low (Fig. 2B). Trehalose levels showed stage-dependent changes, decreasing early and increasing at later stages after induction (Fig. 2C). These results suggest that sugar reserves are continuously depleted and that circulating sugar homeostasis is perturbed in the renal tubule carcinoma model. Analyses of insulin-like peptides further supported systemic metabolic reprogramming in this model. Immunostaining revealed markedly diminished Dilp2 signals in the brains of tumor-bearing flies (Fig. 2D), and quantitative PCR showed that the mRNA levels of *Dilp2*, *Dilp3*, and *Dilp5* were all significantly reduced (Fig. 2E). Given the central role of Dilp signaling in regulating nutrient storage, sugar homeostasis, and growth metabolism in *Drosophila*, these findings indicate that renal tubule carcinoma can disrupt systemic metabolic balance by altering insulin-like peptide expression.

**Figure 2.**
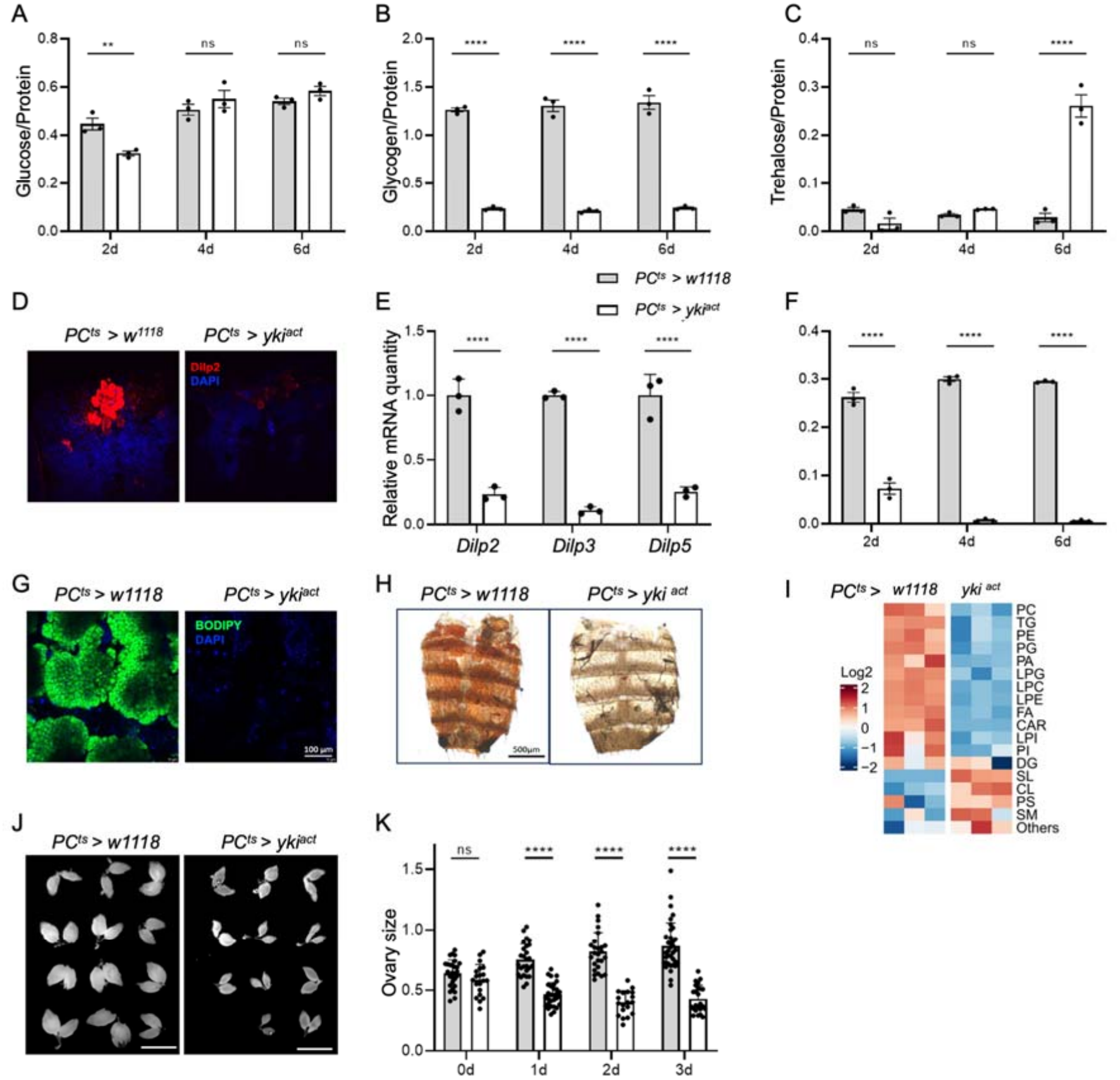
Glucose and lipid metabolism and ovary size in *PC^ts^ > yki^act^* flies. (A-C) Quantification of glucose, glycogen and trehalose from 2 days to 6 days in *PC^ts^ > yki^act^* flies. (D) Immunostaining for Dilp2. (E) Expression analysis of *Dilp2*, *Dilp3*, and *Dilp5* mRNAs in the brain. (F) Quantification of TAG in the whole body from 2 days to 6 days in *PC^ts^ > yki^act^* flies. (G) BODIPY staining of the fatbody. Scale bar: 100 μm. (H) Nile red staining of the abdomen. (I) Profiling of representative lipids in the whole body. (J) Ovary images. Scale bar: 1000 μm. (K) Quantification of ovary size from 0 to 3 days in *PC^ts^ > yki^act^* flies. Data are presented as mean ± SD. ns, not significant; *P < 0.05, **P < 0.01, ***P < 0.001, ****P < 0.0001 (Student’s t test). Transgenes were induced for 5 days (D, E, G–H). Paste figure above the legend.

Lipid metabolism was also substantially affected. Whole-body triglyceride (TAG) content decreased markedly from 2 to 6 days post-induction (Fig. 2F). Consistently, BODIPY staining revealed a significant reduction in lipid droplets within the fat body of the dorsal plate, and Oil Red O staining showed decreased neutral lipid signals in the same region (Fig. 2G, H). Lipidomic analysis further revealed remodeling of multiple representative lipid classes in tumor-bearing flies, with most glycerolipids, glycerophospholipids, and fatty acid-related components showing declining trends (Fig. 2I; Fig. S2A, B). Food intake and excretion were also reduced in tumor-bearing flies (Fig. S2C, D), suggesting that lipid depletion reflects a tumor-induced systemic energy imbalance. In addition, ovarian development was markedly suppressed in female tumor-bearing flies. Ovarian size did not differ significantly between the two groups before induction, whereas ovarian area was significantly reduced in tumor-bearing flies from 1 to 3 days post-induction (Fig. 2J, K). Thus, the renal tubule carcinoma model not only leads to the depletion of sugar and lipid stores and decreased insulin-like peptide expression but is also accompanied by impaired development of reproductive tissues, further reflecting the typical features of cancer-associated systemic metabolic wasting.

To determine whether Malpighian tubule lesions are accompanied by mitochondrial-related transcriptional changes, we analyzed RNA sequencing data from the Malpighian tubules of control and tumor-bearing flies. Of the 800 mitochondrial-related genes examined, 633 reached the differential expression threshold, with 557 downregulated and 76 upregulated. The proportion of differentially expressed mitochondrial-related genes was 79.1%, higher than the 57.1% observed for the remaining genes (Fig. S3A). Their median log2FC was −1.17, compared with 0.12 for the remaining genes (Fig. S3B), indicating an overall downward shift in mitochondrial-related transcripts. When classified by functional module, 128 of 143 genes related to oxidative phosphorylation and the electron transport chain were downregulated, 117 of 143 genes related to mitochondrial ribosomes and translation were downregulated, 22 of 24 ATP synthase-related genes were downregulated, and 33 of 41 genes related to the tricarboxylic acid cycle and pyruvate metabolism were downregulated; all 11 detected electron transport chain genes encoded by the mitochondrial genome were downregulated (Fig. S3C). Heatmaps showed that *mt:ND6*, *CG9396*, and *CG9399* were decreased in the tumor group, whereas *Ldh*, *Hex-t2*, and the cell death-related genes *hid* and *rpr* were upregulated (Fig. S3D, E), suggesting widespread alterations in mitochondrial-related transcriptional programs. Heatmaps organized by energy metabolic pathway further supported this pattern. Most genes related to cytochrome c oxidase, the tricarboxylic acid cycle, F-type ATP synthase, NADH dehydrogenase, and pyruvate dehydrogenase showed reduced expression in tumor Malpighian tubules (Fig. S3F, G). Glycolysis genes showed bidirectional changes: *Pfk*, *Ldh*, *Hex-A*, and *Gapdh2* were elevated, whereas *Pgi*, *Eno*, *Pgk*, and *PyK* were reduced (Fig. S3G). These results indicate that energy metabolic pathways are perturbed in the renal tubule carcinoma model.

### Disruption of the uric acid metabolic pathway in fly renal tubule carcinoma

The Malpighian tubules are the primary organ for the excretion of uric acid and related metabolic products in *Drosophila*. To dissect the mechanisms underlying metabolic waste accumulation in the renal tubule carcinoma model, we first integrated the metabolic pathways of purine degradation to uric acid and its downstream products in both humans and *Drosophila* (Fig. 3A). RNA-seq analysis of genes involved in these pathways revealed that multiple enzyme-encoding genes participating in nucleotide conversion, purine degradation, and downstream uric acid metabolism were markedly altered in tumor-bearing flies (Fig. 3B). Among these, upstream nucleotide metabolism-related genes were generally downregulated, whereas certain genes promoting the conversion of adenosine, hypoxanthine, and xanthine were upregulated, suggesting a rearrangement of purine metabolic flux under tumor conditions. We then used metabolomic profiling to examine metabolite changes in the Malpighian tubule carcinoma model. Whole-body samples from control and tumor-bearing flies separated in hierarchical clustering and OPLS-DA plots (Fig. S4A), and heatmaps of differential metabolites together with VIP ranking revealed overall differences in metabolic profiles between the two groups (Fig. S4B, C). The untargeted metabolomic results were consistent with the transcriptional changes of pathway genes. Compared with controls, upstream metabolites including ribose-5-phosphate, PRPP, AMP, adenosine, adenine, guanosine, guanine, and IMP were generally reduced in tumor-bearing flies, whereas downstream purine degradation products including inosine, hypoxanthine, xanthine, uric acid, 5-hydroxyisourate, and allantoin accumulated (Fig. 3C). Further biochemical quantification showed that whole-body uric acid content was significantly elevated in tumor-bearing flies from 2 days post-induction onward and exhibited a progressively worsening trend (Fig. 3D). These results indicate that the uric acid metabolic pathway becomes progressively imbalanced in the renal tubule carcinoma model, leading to the accumulation of uric acid and related metabolic wastes at later disease stages.

**Figure 3.**
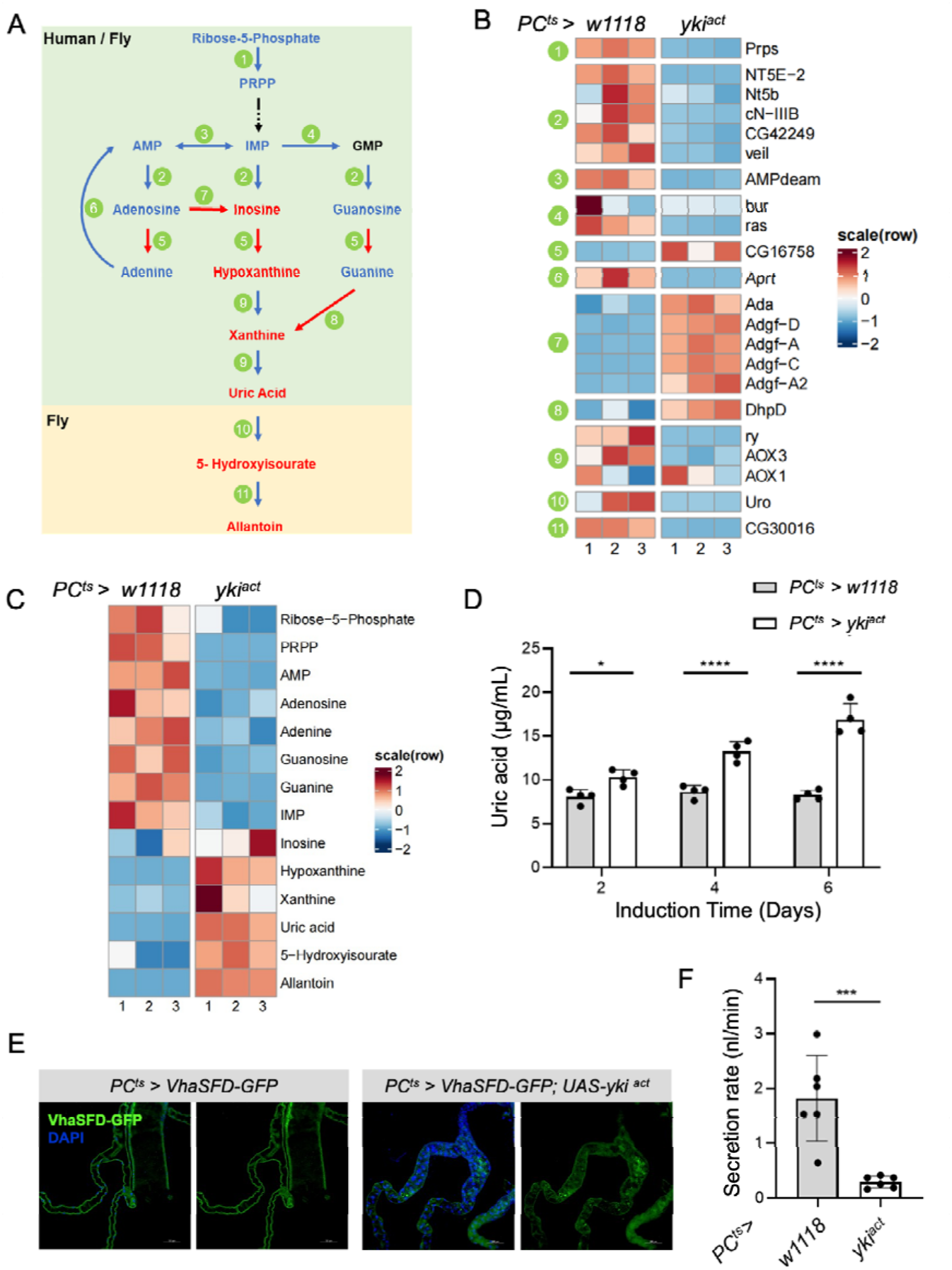
Uric acid metabolism and renal tubule lumen morphology. (A) Metabolites distribution of the Uric Acid pathway in the human and fly. The numbers represent the enzymes involved at each step. (B) Expression analysis of genes encoding enzymes involved in uric acid metabolism. Three biological replicates were included for both the control and *PC^ts^ > yki^act^* flies. (C) Metabolomic analysis of compounds within the uric acid metabolic pathway. (D) Quantification of uric acid in the whole body from 2 days to 6 days in *PC^ts^ > yki^act^* flies. (E) Morphological changes in the tubule lumen. VhaSFD-GFP labeling revealed a typical, well-organized lumen structure in control flies, whereas the lumen appeared disorganized and disrupted in tumor-bearing flies. (F) Tubule secretion assays by the Ramsay method (n = 6).

In addition to metabolic pathway abnormalities, Malpighian tubule structure and secretory capacity were compromised. VhaSFD-GFP labeling showed that the tubule lumen in controls was clearly delineated and continuous, whereas after yki activation the luminal structure became thickened and disorganized, with irregular tissue boundaries (Fig. 3E). *Ex vivo* secretion assays showed that the secretory capacity of tubules from the tumor model was significantly reduced (Fig. 3F). Together with the stone formation results shown in Fig. 1, these findings indicate that tumor-bearing flies exhibit concurrent uric acid metabolic abnormalities, luminal structural disruption, and impaired excretory function, which collectively promote the accumulation of uric acid and other metabolic wastes.

### Single-cell survey reveals abnormal cell composition in fly renal tubule carcinoma

To understand the alterations in cellular composition and cell states in the renal tubule carcinoma model, we performed single-nucleus RNA sequencing on Malpighian tubules from tumor-bearing and control flies. Integrative analysis identified five major cell populations in the UMAP embedding: initial and transitional principal cells (ISPC), main segment principal cells (MSPC), lower segment principal cells (LSPC), renal stem cells (RSC), and stellate cells (SC) (Fig. 4A). These cell types correspond to the known functional zonation and cellular identities of the *Drosophila* Malpighian tubules, providing a basis for comparing changes in cellular composition under tumor conditions. Cell proportion analysis revealed that the cellular composition of the Malpighian tubules was substantially remodeled in tumor-bearing flies. Compared with controls, the proportion of LSPCs was markedly increased and LSPCs became the dominant population in tumor-like tissue, whereas the proportions of MSPCs and SCs declined, with the SC population nearly disappearing (Fig. 4B). These results suggest that yki hyperactivation may disrupt the homeostatic zonation of Malpighian tubule principal cells and is accompanied by the loss of the stellate cell population that supports ion and water transport.

**Figure 4.**
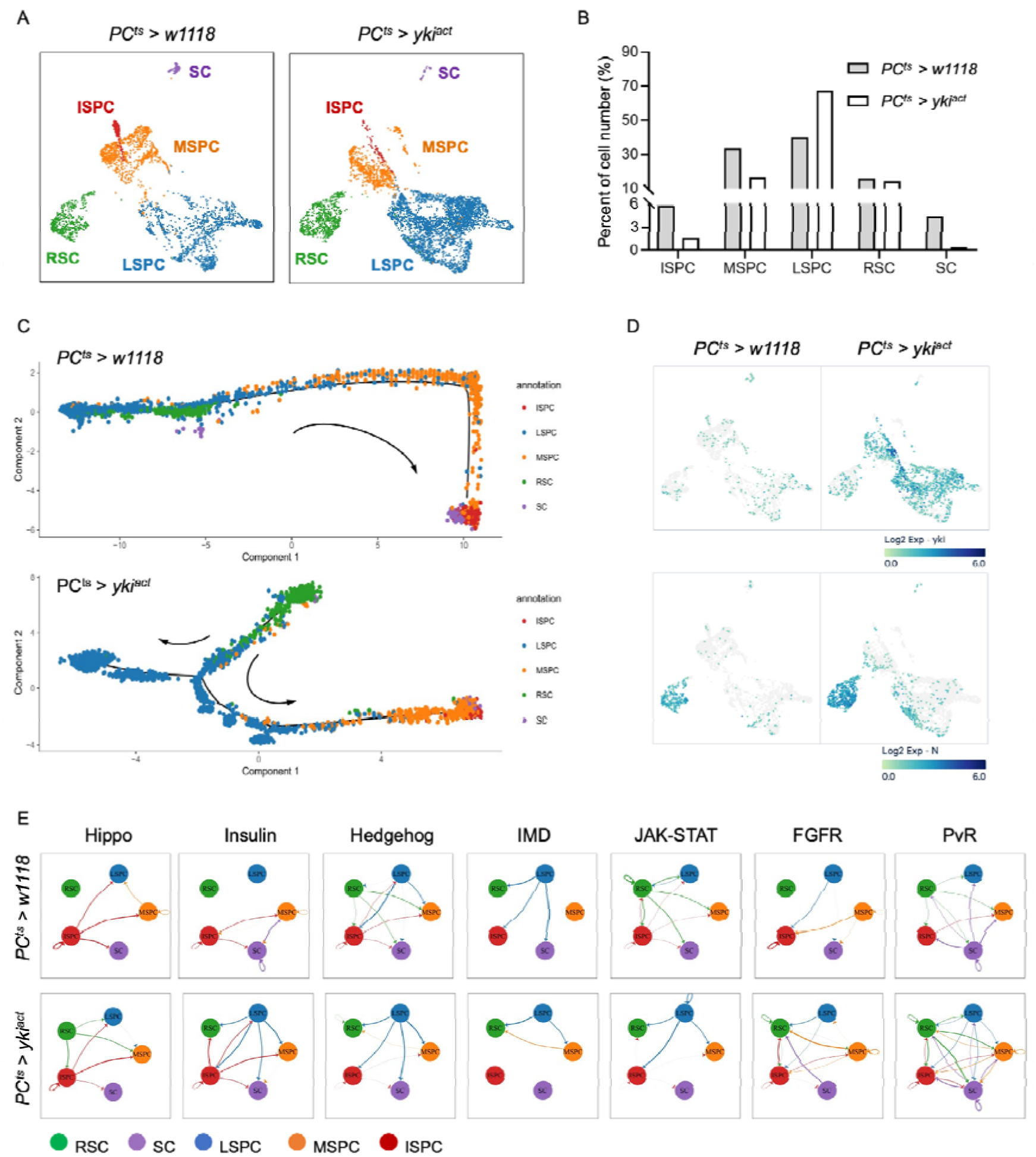
Single-cell survey of fly renal tubule carcinoma. (A) A UMAP indicating the MT cell types of *PC^ts^ > w1118* and *PC^ts^ > yki^act^* flies. ISPC (initial and transitional principal cells), MSPC (main segment principal cells), and LSPC (lower segment principal cells), RSC (renal stem cells) and SC (stellate cells). (B) Percentage of cells in each cluster in *PC^ts^ > w1118* and *PC^ts^ > yki^act^* flies. (C) The changes of cell lineages were inferred using Slingshot. The lineage in *PC^ts^ > w1118* is from RSC to PC and SC: RSC → LSPC → MSPC → ISPC or SC. The first lineage in *PC^ts^ > yki^act^* is from RSC to PC and SC: RSC → LSPC → MSPC → ISPC or SC, another lineage in *PC^ts^ > yki^act^* is from RSC to LSPC. (D) Visualization of *yki* and *N* expression patterns across cell clusters. (E) Cell-cell communication analysis in *PC^ts^ > w1118* and *PC^ts^ > yki^act^* flies. Each of the 5 cell clusters is displayed in a different color. The predicted interaction between two clusters is indicated by a color curve. The thickness of the curve indicated the strength of the interaction.

Pseudotime analysis further revealed altered cell state transition trajectories. In control Malpighian tubules, the trajectory inferred by Slingshot proceeded mainly from RSCs through LSPCs and MSPCs and then differentiated into ISPCs or SCs; in contrast, in tumor-bearing Malpighian tubules, in addition to retaining part of the trajectory from RSCs toward principal cells and stellate cells, an aberrant branch directing RSCs toward LSPCs emerged, accompanied by expansion of the LSPC population (Fig. 4C). This trajectory shift suggests that the cellular differentiation program is reset under tumor conditions and that some cells may arrest in or accumulate at aberrant transitional states. Gene expression analysis showed that induced *yki* was broadly expressed in the principal cells of tumor-like Malpighian tubules and that, in addition to its expression in renal stem cells, the stem cell marker gene *Notch (N)* was expressed in LSPCs, the dominant population in tumor-like tissue, indicating that LSPCs acquire certain stem cell-like properties under *yki* induction (Fig. 4D). Further intercellular communication inference indicated that the interaction strength and direction of multiple signaling pathways, including Hippo, Insulin, Hedgehog, IMD, JAK-STAT, FGFR, and Pvr, were remodeled (Fig. 4E; Fig. S5). These results indicate that tumor-bearing flies exhibit not only local cell proliferation in the Malpighian tubules but also systemic alterations in cell identity, differentiation trajectories, and paracrine communication networks. This single-nucleus dataset provides new molecular and cellular insights into the initiation and physiological impact of renal tubule carcinoma.

### Altered expression of physiology-related genes across cell clusters

To further elucidate the molecular mechanisms underlying the phenotypes observed in the *Drosophila* renal tubule carcinoma model, we analyzed single-nucleus transcriptomic datasets to investigate the expression of genes associated with tissue architecture, ion transport, water homeostasis, and acid–base balance in principal cells (PCs) and stellate cells (SCs). The results revealed altered expression of several genes involved in morphological maintenance in the SC population, including *RhoGEF64C*, *Frq2*, *dlg1*, and *CG10939*. In addition, genes associated with anion transport and water homeostasis, such as *SecCl*, *ClC-a*, *Drip*, and *Prip*, showed an overall reduction in expression or aberrant expression patterns under tumor-bearing conditions (Fig. 5A). These findings suggest that the structural integrity and transepithelial transport programs of SCs may be compromised.

**Figure 5.**
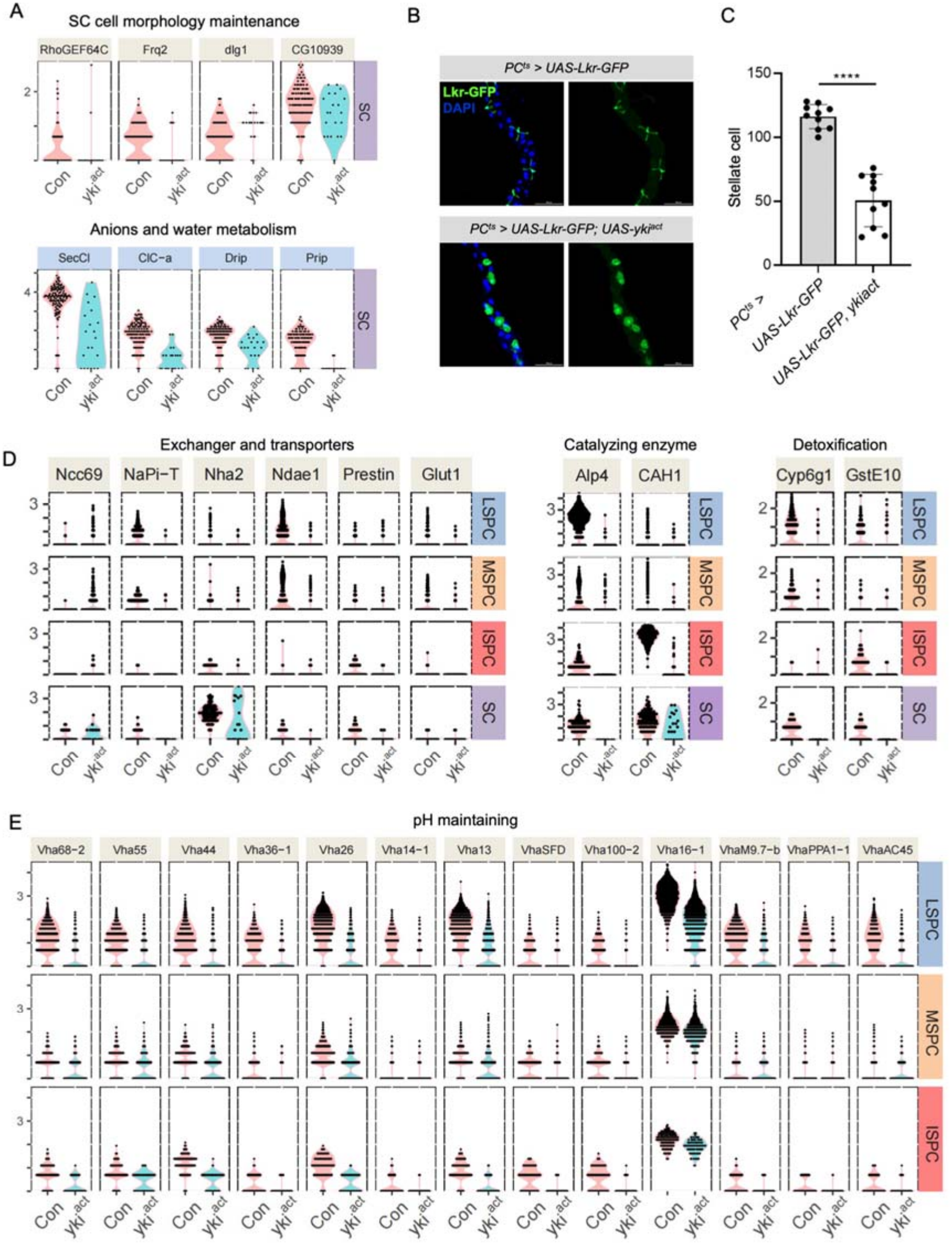
Functional investigation of principal cells and stellate cells in *PC^ts^ > yki^act^* flies. (A) Expression of genes related to SC morphology maintenance and anion and water metabolism in SCs from snRNA-Seq data. Violin plots display the distribution of expression values, with black dots representing individual nuclei. (B) Stellate cell shape (marked by Lkr-GFP) phenotype in *PC^ts^ > yki^act^* and control flies. Green indicates Lkr-GFP, and blue indicates DAPI-labeled nuclei. The corresponding GFP single-channel images are shown on the right. Scale bars, 100 μm. (C) Statistics of cell number of stellate cells (GFP+) in *PC^ts^ > yki^act^* and control flies. Data are presented as mean ± SD, with n = 10 for the control group and n = 10 for the tumor group, analyzed using Tukey’s multiple comparisons test; ****P < 0.0001. (D) Expression of genes involved in exchanger and transporters, catalyzing enzyme, detoxification in PCs and SCs from snRNA-Seq data. (E) Expression of genes involved in body pH maintaining in PCs from snRNA-Seq data. Experiments were performed using adult females, and transgene expression was assessed after 4 days of induction at 29 °C.

Consistent with this interpretation, tissue-level imaging supported these observations. In control Malpighian tubules, Lkr-GFP-labeled SCs were regularly distributed along the tubule wall in an evenly spaced pattern. In contrast, SC-associated signals were reduced in tumor-bearing flies, and the cells exhibited a more rounded morphology (Fig. 5B). Quantitative analysis further demonstrated a significant decrease in the number of GFP-positive SCs in the tumor model (Fig. 5C). Given the essential roles of SCs in chloride and water transport, the reduction in SC abundance, together with the downregulation of functional genes, may contribute to impaired Malpighian tubule secretory capacity and disrupted systemic fluid homeostasis in tumor-bearing flies.

The functional gene expression profiles of both PCs and SCs also showed widespread alterations. Genes involved in ion exchange and solute transport, including *Ncc69*, *NaPi-T*, *Nha2*, *Ndae1*, *Prestin*, and *Glut1*; genes associated with catalytic processes, such as *Alp4* and *CAH1*; and detoxification-related genes, including *Cyp6g1* and *GstE10*, displayed cell type-specific expression abnormalities across distinct PC and SC subpopulations (Fig. 5D). Furthermore, multiple V-ATPase-associated genes, including *Vha68-2*, *Vha55*, *Vha44*, *Vha36-1*, *Vha26*, *Vha14-1*, *Vha13*, *VhaSFD*, *Vha100-2*, *Vha16-1*, *VhaM9.7-b*, *VhaPPA1-1* and *VhaAC45*, showed an overall decrease in expression or altered expression distributions within the PC population (Fig. 5E). These transcriptional alterations are consistent with the observed hemolymph acidification (Fig. 1E) and reduced Malpighian tubule secretory activity (Fig. 3F), suggesting that tumor-induced remodeling of cellular composition ultimately compromises ion transport, acid–base homeostasis, and metabolic waste clearance in the Malpighian tubules.

### Renal tumors regulate water homeostasis via Pvf2-Pvr signaling

The above results demonstrated that *yki^act^*-induced aberrant cell proliferation was predominantly localized to the basal region of the Malpighian tubules, where LSPCs and RSCs constitute the major cell populations. In contrast, no apparent proliferative activity was observed in the distal region, which is composed primarily of ISPCs, MSPCs, and SCs (Fig. 6A). On the basis of this spatial distribution, we subdivided the Malpighian tubules into tumor and non-tumor regions and systematically evaluated the potential involvement of signaling pathways in mediating interregional communication from the tumor region to the non-tumor region. By integrating changes in the expression of secreted proteins, we further screened candidate genes in the context of Malpighian tubule tumorigenesis. Different genetic perturbations produced distinct phenotypic effects (Fig. S6A). Knockdown of either *Obsc* or *Eip78c* attenuated the fluorescence signals associated with kidney stones (Fig. S6B). Knockdown of *Mmp2*, *bnl*, *Pvf1*, or *Pvf2* reduced the elevated whole-body uric acid levels (Fig. S6C–F). However, *Pvf1* knockdown did not noticeably alleviate water retention (Fig. S6G). Knockdown of *upd3* or *Nrg*, like that of *Pvf2* or *Pvf3*, reduced the water-to-dry weight ratio (Fig. S6G–I). Notably, *upd3* knockdown extended the lifespan of tumor-bearing flies (Fig. S6J). These differential phenotypic effects suggest that fluid imbalance, kidney stone formation, and shortened lifespan may be driven by partially distinct pathological processes.

**Figure 6.**
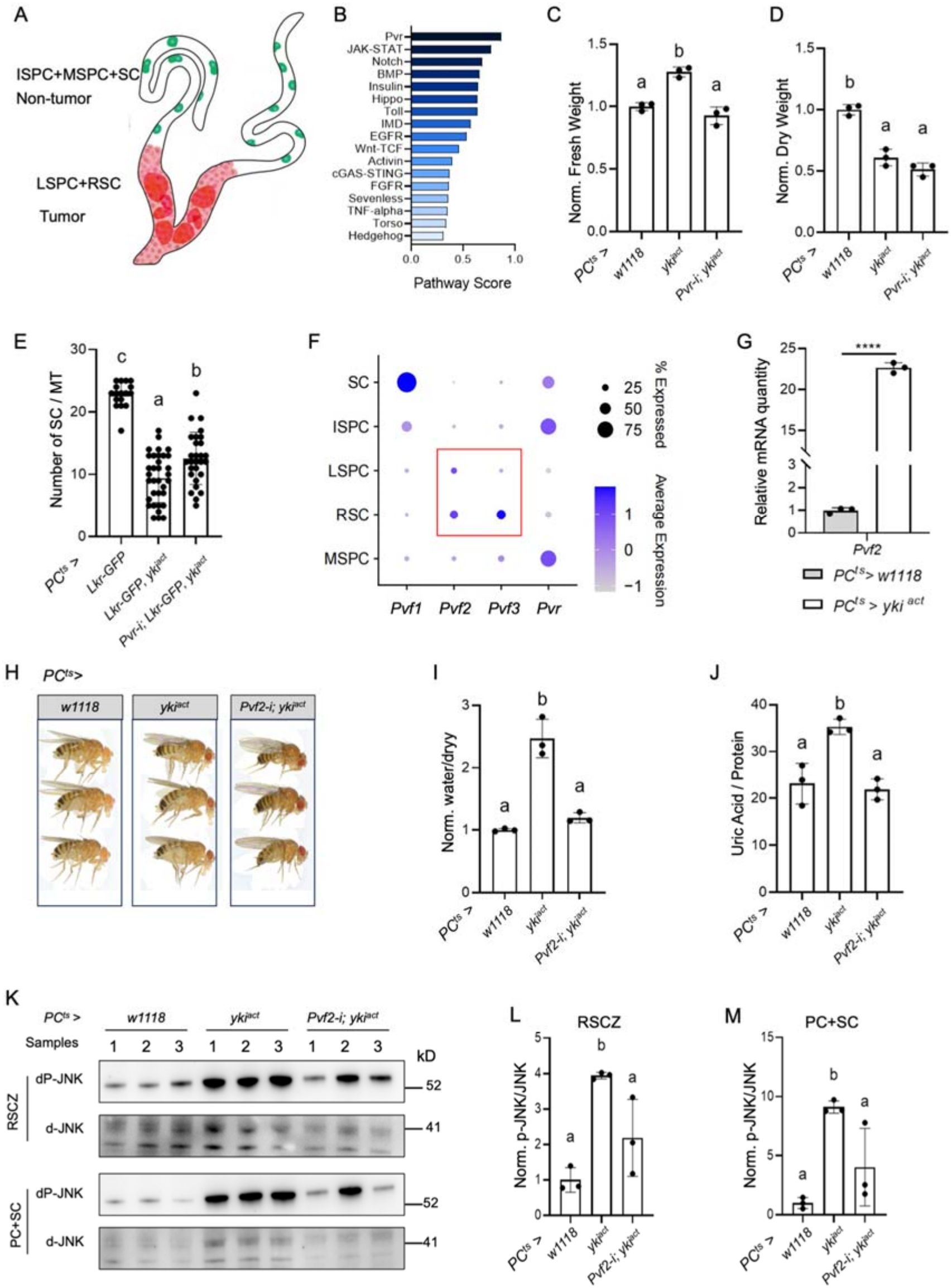
Pvf2/Pvr and JNK participate in renal tubule carcinoma-induced disruption of water homeostasis. (A) Schematic illustration of the tumor region and non-tumor region in the Malpighian tubules. Tumorous proliferation is mainly located in the basal region composed of LSPCs and RSCs, whereas the distal region mainly comprises ISPCs, MSPCs, and SCs. (B) Inter-regional communication screening of 17 candidate signaling pathways based on single-nucleus transcriptomic data. Pathway scores integrate ligand availability in the tumor region, receptor availability in the non-tumor region, cell-type specificity, and tumor-associated expression changes. (C, D) Normalized fresh weight (C) and normalized dry weight (D) of flies from the control, tumor, and tumor-background Pvr knockdown groups. (E) Number of Lkr-GFP-labeled stellate cells per Malpighian tubule. Each data point represents the mean of one Malpighian tubule branch. (F) Dot plot showing the expression of *Pvf1*, *Pvf2*, *Pvf3*, and *Pvr* across Malpighian tubule cell populations. Dot size indicates the proportion of cells expressing the gene, and color indicates the mean expression level. (G) Relative mRNA expression of *Pvf2* in the control and *yki^act^* groups. (H) Representative images of flies from the control, tumor, and tumor-background *Pvf2* knockdown groups. Scale bar, 1 mm. (I) Relative changes in the water-to-dry weight ratio of flies in each group. (J) Whole-body uric acid content of flies in each group, normalized to total protein content. (K) Western blot analysis of phosphorylated JNK and total JNK levels in different regions of Malpighian tubules from the control, tumor, and *Pvf2* knockdown groups. RSCZ indicates stem cell zone (SCZ); PC+SC indicates principal cells plus stellate cells (PC+SC). Three independent biological replicates are shown for each group. (L, M) Quantitative analysis of the phosphorylated JNK-to-total JNK ratio from (K). Values were normalized to those of the control group.

Based on these screening results, we further integrated ligand availability in the tumor region, receptor availability in the non-tumor region, cell type specificity, and tumor-associated expression changes to prioritize candidate signaling pathways. Among the candidates, Pvr signaling received the highest composite score (Fig. 6B), suggesting that this pathway may mediate local interregional communication within the Malpighian tubules. To test the functional contribution of Pvr signaling to water homeostasis, we knocked down *Pvr* in the Malpighian tubule tumor background. Compared with the tumor group, *Pvr* knockdown significantly reduced the fresh body weight of tumor-bearing flies, restoring it to a level close to that of the control group (Fig. 6C). However, dry body weight remained comparable to that of the tumor group, with no apparent recovery (Fig. 6D). These findings indicate that inhibition of Pvr signaling primarily reduces excess water retention in the body without substantially reversing tumor-associated tissue wasting. Further Lkr-GFP imaging revealed that *Pvr* knockdown significantly increased the number of SCs in the Malpighian tubules compared with the tumor group, although SC abundance remained below control levels (Fig. 6E; Fig. S7A). These observations suggest that suppression of Pvr signaling partially restores SC homeostasis disrupted by tumorigenesis.

We next compared the three known ligands of *Pvr*, namely *Pvf1*, *Pvf2*, and *Pvf3*. Single-nucleus transcriptomic analysis revealed that *Pvf2* expression was predominantly detected in LSPCs and RSCs, whereas *Pvr* was more highly expressed in ISPCs, MSPCs, and SCs (Fig. 6F). qPCR analysis further confirmed that *Pvf2* transcript levels were elevated in tumor-bearing Malpighian tubules (Fig. 6G). Consistent with the screening results, *Pvf1* knockdown failed to noticeably alleviate water retention, whereas knockdown of either *Pvf2* or *Pvf3* reduced the water-to-dry weight ratio (Fig. S6G). Moreover, *Pvf2* knockdown alleviated abdominal enlargement and reduced the elevated whole-body uric acid levels to values approaching those of the control group (Fig. 6H–J; Fig. S6F, H). Thus, *Pvf2* exhibited relatively consistent effects on both water retention and uric acid accumulation. Following *Pvf2* knockdown, SC abundance showed only a decreasing trend that did not reach statistical significance (Fig. S7B).

SCENIC analysis of the single-nucleus transcriptomic data revealed bimodal AUCell score distributions for the Jra and kay regulons, indicating subpopulations with higher inferred regulon activity (Fig. S8A, B). The two regulons clustered at the top of the binarized activity heatmap. The inferred activity of the Jra regulon was higher in tumor LSPCs and MSPCs, and the kay regulon showed higher activity in tumor ISPCs and MSPCs. These findings suggest that *yki^act^* is associated with enhanced Jra/kay-related transcriptional programs. Because JNK is a key downstream effector of Pvr signaling in the Malpighian tubules (34), we examined JNK phosphorylation levels separately in the basal RSC region and in the distal region containing principal cells and stellate cells. Expression of *yki^act^* significantly elevated the ratio of phosphorylated JNK to total JNK in both regions. Notably, knockdown of *Pvf2* markedly attenuated this increase, bringing JNK activation levels closer to those of the control group (Fig. 6K–M). Collectively, these findings indicate that enhanced Pvf2 signaling under tumor-bearing conditions contributes to aberrant JNK activation in distinct regions of the Malpighian tubules and support the involvement of the Pvf2-Pvr–JNK axis in tumor-associated disruption of water homeostasis.

## Discussion

In this study, we established a *Drosophila* model of renal tumor-associated cachexia by activating *yki* in adult Malpighian tubule principal cells, which resulted in localized cellular hyperproliferation accompanied by systemic physiological dysfunction. We observed the concurrent occurrence of impaired Malpighian tubule secretory capacity, uric acid accumulation, abdominal fluid retention, and systemic wasting. These findings indicate that lesions originating in excretory tissues can disrupt systemic homeostasis, recapitulating key phenotypic features of cachexia. This model provides an opportunity to investigate how primary lesions in excretory tissues elicit responses in distant organs within the same individual. Previous studies have demonstrated that Pvf1 secreted by intestinal tumors can remotely activate Pvr-JNK signaling in the Malpighian tubules, resulting in renal injury phenotypes (34). In contrast, the present study focuses on locally induced lesions in the Malpighian tubules, thereby providing an opportunity to further investigate how localized proliferation and excretory dysfunction interact. Our findings thus reveal an alternative link between tumorigenesis and impaired excretory function, and this model recapitulates certain pathological processes associated with renal tubular disease.

A core function of the kidney is filtration. Previous single-nucleus atlases have revealed distinct regional and molecular characteristics of principal cells, stellate cells, and renal stem cells, and efficient secretion by the Malpighian tubules relies on the coordinated activities of different cell types (27). Principal cells mediate energetically demanding ion transport, whereas stellate cells provide essential pathways for chloride and water transport. Functional studies of Drip, Prip, and SecCl support this division of labor (36, 37). In the present study, both the signal intensity of stellate cell markers and the absolute number of stellate cells were reduced, accompanied by altered expression of V-ATPase- and water transport-related transcripts. These changes were consistent with the observed reduction in *ex vivo* secretory activity. Nevertheless, the apparent decrease in the relative proportion of stellate cells may partly reflect their dilution as a consequence of principal cell expansion. The distal principal cell population expanded, accompanied by alterations in expression patterns associated with renal stem cells. The single-nucleus atlas of the Malpighian tubules provides a reference for interpreting these regional differences (27). In injury models, renal stem cells in the lower tubule can locally replenish principal cells but do not contribute to the regeneration of distal stellate cells (38). Elevated uric acid levels emerged at later stages after induction and coincided with enhanced kidney stone-associated signals and reduced secretory activity. Whole-fly metabolomic profiling further revealed widespread alterations in purine metabolite profiles. Collectively, these findings suggest impaired uric acid homeostasis; however, they do not distinguish the relative contributions of increased uric acid production and reduced excretion. In an intestinal tumor model, NF-κB activation in renal-like tissues induces uric acid imbalance and affects survival independently of tissue wasting (33). This finding indicates that uric acid dysregulation and systemic wasting do not necessarily change in parallel.

Flies bearing renal tubule carcinoma also exhibited reduced glycogen and triglyceride levels, ovarian atrophy, and flight muscle damage. These phenotypes overlap with those reported in previous *Drosophila* tumor-associated wasting models. Intestinal *yki*-driven tumors can suppress peripheral insulin signaling through ImpL2 (29). Similarly, another class of malignant *Drosophila* tumors induces wasting of muscle, fat, and reproductive tissues through ImpL2 (39). Previous studies of *Drosophila* tumors have further demonstrated that host muscle wasting can participate in a systemic metabolic circuit involving nutrient acquisition by tumors. Both tumor–host amino acid cycling and muscle REPTOR activation can alter host energy utilization (40). Intestinal *yki*-driven tumors can also promote tissue degeneration by altering muscle energy metabolism (41). However, these precedents do not establish that the same mechanisms operate in our model. For example, knockdown of ImpL2 in the Malpighian tubules of tumor-bearing flies did not significantly rescue systemic wasting. Although we observed similar distal phenotypes, the secreted factors or nutrient-related pathways through which Malpighian tubule lesions affect muscle tissue remain unidentified. We also observed reduced food intake, suggesting that alterations in nutrient intake may exacerbate systemic fat and muscle wasting.

Single-nucleus transcriptomic analysis revealed an increased proportion of LSPCs, a decreased proportion of SCs, and altered expression of genes associated with transport functions. Holcombe and Weavers (2023) demonstrated that principal cells and stellate cells in the *Drosophila* Malpighian tubules have distinct metabolic requirements and cooperate to maintain excretory function(42). In our model, *Pvf2* was enriched in lower principal cells (LSPCs) and the renal stem cell population (RSCs), whereas *Pvr* was distributed across other Malpighian tubule cell populations. Genetic perturbation of either *Pvf2* or *Pvr* alleviated water retention, whereas *Pvf2* knockdown additionally reduced uric acid levels and JNK phosphorylation. These findings support the involvement of Pvf2/Pvr signaling in the observed pathological phenotypes. Previous *Drosophila* tumor models have shown that Pvf1 can promote tissue wasting through host Pvr-MEK signaling or induce excretory dysfunction through Pvr-JNK signaling in the Malpighian tubules (31, 34). In addition, ITPF secreted by intestinal tumors can act directly on *TkR99D* in stellate cells to inhibit fluid excretion (27). Thus, similar abdominal swelling phenotypes may arise through distinct ligand-receptor interactions involving different target cell populations. Whole-tubule transcriptomic analysis in the present study also revealed a general reduction in genes associated with mitochondrial oxidative energy production, accompanied by increased expression of certain glycolysis- and stress-related genes. These findings provide a testable explanation for the observed decline in secretory capacity. However, changes in cellular composition may influence bulk transcriptional signals, and pseudotime analysis and gene expression distributions alone cannot establish lineage conversion or demonstrate mitochondrial dysfunction.

Our findings indicate that no single signaling pathway is sufficient to explain the full spectrum of systemic phenotypes. Future studies should independently assess cell type-specific secretion, metabolic fluxes, and responses in distant organs under matched induction time points and tumor burdens. Such experiments will help establish the causal sequence between impaired Malpighian tubule excretory function and systemic wasting, and will also define the independent contributions of individual genetic interventions.

## Materials and Methods

### Drosophila stocks

*Drosophila* rearing and genetic crosses were performed in a controlled environmental incubator under a 12 h light:12 h dark photoperiod. The rearing temperature was set to 18 °C, 25 °C, or 29 °C depending on experimental requirements.

The following strains were obtained from the Bloomington *Drosophila* Stock Center (BL), Vienna *Drosophila* Resource Center (v), Tsinghua Fly Center (TH), National Institute of Genetics *Drosophila* Stock Center (NIG), and FlyORF: CG31272-GAL4 (BL #76171), esg-sfGFP (BL #78333), tsh-Gal4 (BL #3040), Alp4-Gal4 (BL #30840), Uro-Gal4 (BL #91415), Sco/CyO; tub-Gal80^ts^ (BL #7018); tub-Gal80^ts^; TM2/TM6B, Tb (BL #7019), UAS-yki3SA (BL #28817), w1118 (BL #3605), UAS-Pvf2-i (TH201501120.S), UAS-Pvf2-i (NIG-13780R-1), UAS-Pvf1-i (v102699), UAS-Pvf3-i (TH3890), UAS-Swim-i (BL #54015), UAS-eys-i (v106942), UAS-Obsc-i (v106267), UAS-Eip78C-i (BL #44390), UAS-frac-i (v104254), UAS-Mmp2-i (TH201501124.S), UAS-Nrg-i (TH3730), UAS-ImpL2-i (NIG-15009R), UAS-Upd3-i (TH201501156.S), and UAS-bnl (BL #64232).

### Lifespan analysis

Lifespan analysis was performed as previously described (34). Newly eclosed flies were collected within 24 h and maintained at a density of 20 females and 5 males per vial. Flies were raised for 2 d at 18 °C under 70% humidity and a 12 h light:12 h dark cycle. Flies were then shifted to 29 °C to induce transgene expression, and lifespan assays were initiated under the same humidity and photoperiod conditions. Flies were transferred to fresh vials every other day, and dead flies were counted daily.

### Flies weight and bloating measurements

To measure fresh and dry fly mass, pre-dried 1.5 mL microcentrifuge tubes were weighed (a). Four female flies induced for 5 d were placed in each tube, and the combined fresh mass was recorded (b). The samples were then dried at 65 °C to constant mass and weighed again (c). Fresh fly mass was b − a, dry fly mass was c − a, and water mass was b − c. The water-to-dry weight ratio was calculated as (b − c)/(c − a).

### Uric acid, lipid and carbohydrate measurements

Uric acid was measured using the Uric Acid Assay Kit (G012-2-1; Nanjing Jiancheng Bioengineering Institute). Whole fly carbohydrates and triglycerides were measured as described previously (31). To prepare fly lysates for metabolic assays, we homogenized 4 flies from each group with 300 μL PBS supplemented with 0.2% Triton X-100 and heated at 70 °C for 10 min. The supernatant was collected after centrifugation at 3,000 × g for 1 min at 4 °C. 10 μL of supernatant was used for protein quantification using Bradford Reagent (Sigma, B6916-500ML). Whole-body uric acid levels were measured from 5 μL of supernatant at 22 °C for 30 min using the uric acid assay kit following the manufacturer’s protocol. Whole-body trehalose levels were measured from 10 μL of supernatant treated with 0.2 μL trehalase (Megazyme; E-TREH) at 37 °C for 30 min using glucose assay reagent (Megazyme; K-GLUC) following the manufacturer’s protocol. Whole-body glycogen levels were determined from 10 μL of supernatant preincubated with 1 μL amyloglucosidase (Sigma-Aldrich; A7420) at 37 °C for 30 min using glucose assay reagent (Megazyme; K-GLUC). We subtracted the amount of free glucose from the measurement and then normalized the subtracted values to protein levels in the supernatant. To measure whole body triglycerides, we processed 10 μL of supernatant using a Serum Triglyceride Determination kit (Sigma, TR0100). We subtracted the amount of free glycerol from the measurement and then normalized the subtracted values to protein levels.

### Hemolymph pH measurement

Hemolymph pH was measured after 5d induction using a pyranine assay adapted from Ghosh and O’Connor (43). For each sample, 1.5 μL of hemolymph was mixed with 1.5 μL of 2.4 mM pyranine solution (GLPBIO; GC30145), yielding a final dye concentration of 1.2 mM. Samples were handled on ice and protected from light throughout the assay. The mixture was briefly centrifuged to pellet cells and debris. The absorbance spectrum of the supernatant was recorded using a multichannel NanoDrop spectrophotometer, and the ratio of absorbance at 450 nm to that at 405 nm (A_450_/A_405_) was calculated. For calibration, 50 mM Tris–HCl was titrated to prepare pH standards from 6.4 to 7.8 in 0.2-unit increments. The absorbance ratios of the pyranine-containing standards were plotted against their pH values, and sample pH was determined by interpolation from the resulting calibration curve.

### Transmission electron microscope

For TEM, the five-day-old female flies were collected and dissected in phosphate-buffered saline (PBS), and the heads and internal organs were removed while keeping the thoracic and abdominal cavities intact. Samples were fixed in 2.5% glutaraldehyde at 4 °C After fixation, samples were dehydrated through a graded acetone series (30%–100%) and embedded in epoxy resin. Ultrathin sections (approximately 100 nm) were prepared and used for observation of thoracic muscle tissues. Images were acquired using a Hitachi H-7700 transmission electron microscope.

### Excretion assays

The detection of Malpighian tubule secretory capacity (Ramsay assay) was performed according to previously reported methods (36, 44). Five-day-old adult flies were collected and dissected in fresh Schneider’s medium (Sigma-Aldrich, S0146, containing L-glutamine and sodium bicarbonate) to isolate intact Malpighian tubules. Freshly isolated Malpighian tubules were then transferred into wells of a custom-made secretion chamber for secretion assays. The secretion chamber was prepared by coating the bottom of a 30 mm culture dish with paraffin wax, followed by making small wells in the wax layer and inserting insect pins. During the assay, the chamber surface was covered with mineral oil (Sigma-Aldrich, 330760-1L), and artificial hemolymph containing Amaranth dye (Sigma-Aldrich, A1016-50G) was added into the paraffin wells. One end of the Malpighian tubule was wrapped around the metal pin, while the other end was immersed in the artificial hemolymph droplet, with the ureter positioned between the metal pin and the droplet. The entire tubule was submerged in mineral oil. The diameter of secreted fluid droplets formed at the end of the ureter was recorded every 60 min, and droplet volume and secretion rate were subsequently calculated.

### Metabonomics

Fifty milligrams of five-day-old female flies treated at 29 °C were collected and suspended in 400 μL pure water, followed by cold grinding to homogenize the samples. 1 mL of methanol and 500 μL of chloroform were added, and the mixture was vortexed and incubated at room temperature for 30 min. 500 μL of chloroform and 500 μL of water were added, and the mixture was gently vortexed for 10 cycles to avoid emulsification. The samples were centrifuged at 1200 rpm for 10 min, and the upper and lower layers were separately transferred to new tubes. The upper layer was freeze-dried and reconstituted in 100 μL of acetonitrile and water at a volume ratio of 1:1. The lower layer was evaporated under nitrogen and reconstituted in 100 μL of a working solution of dichloromethane, isopropanol, acetonitrile, and water at a volume ratio of 20:65:35:5. The solution was centrifuged at 4 °C at 12,000 rpm for 20 min, and the supernatant was collected for mass spectrometric analysis. Both the experimental and control groups included three biological replicates.

Chromatographic separation was performed on a Thermo Vanquish Flex UHPLC system equipped with a Hypersil Gold C18 column (2.1 × 150 mm, 1.9 μm) maintained at 40 °C with a flow rate of 0.3 mL/min. In positive ion mode, the mobile phases were 0.1% formic acid in water (A) and 0.1% formic acid in methanol (B). In negative ion mode, the mobile phases were 2 mM ammonium formate in water (A) and methanol (B). The injection volume was 1 μL. The gradient started at 2% B, increased to 98% B over 16 min, and returned to initial conditions by 18 min. Mass spectrometric detection was performed on a Q Exactive Plus (Thermo) operated in positive/negative switching mode. The spray voltage was 3500 V for positive mode and 2800 V for negative mode. The vaporizer temperature was 350 °C and the capillary temperature was 275 °C. Sheath gas and auxiliary gas were set at 40 and 10 arbitrary units, respectively. The scan range was m/z 70–1050 with a resolution of 70,000 for MS1 and 17,500 for MS/MS.

### Single nucleus isolation and sequencing

Following previously reported methods, *Drosophila* Malpighian tubules were dissociated into single nuclei (27). Briefly, intact Malpighian tubules were dissected under a microscope from control and *yki^act^* adult females at 5 days post-induction and immediately transferred to 1.5 mL EP tubes, with 30 flies per group. To avoid prolonged exposure of tissues to room temperature, samples were snap-frozen in liquid nitrogen and stored long-term at −80 °C. For preparation of the single-nucleus suspension, samples were thawed from −80 °C, resuspended in 100 μL PBSA, centrifuged at 800 g for 30 s at 4 °C, and the supernatant was removed before adding 1 mL lysis buffer. The samples containing lysis buffer were then transferred to a 2 mL Dounce homogenizer. Nuclei were released by 20 strokes with a loose pestle followed by 20 strokes with a tight pestle on ice. Subsequently, samples were filtered through a 40 μm cell strainer to remove large debris, centrifuged at 800 g for 10 min at 4 °C, and the supernatant was removed. The pellet was resuspended by inversion in 1000 μL PBS/0.5% BSA containing RNase inhibitor, and the samples were filtered through a 40 μm Flowmi into new EP tubes. Nuclei were stained with Hoechst 33342 for more than 5 min. FACS was then performed, and single nuclei were collected into tubes for 10x Genomics.

Single nucleus RNA sequencing libraries were prepared using the 10x Genomics Chromium Single Cell 3’ Reagent Kit v3 (Chromium, PN-1000075) following the manufacturer’s protocol. Cell suspensions were loaded onto a Chromium Controller with a Single Cell Chip A to generate gel beads-in-emulsion (GEMs), each containing an individual cell with barcoded gel beads and reverse transcription reagents. Messenger RNA from each cell was reverse transcribed to complementary DNA carrying unique molecular barcodes. After GEM generation, emulsions were broken and cDNA was purified with DynaBeads MyOne Silane Beads (Thermofisher, 37002D), followed by PCR amplification and purification with SPRIselect magnetic beads. Amplified cDNA underwent fragmentation, end repair, A-tailing, adaptor ligation, and index PCR to produce sequencing-ready libraries. Library quality and fragment size were examined with an Agilent 2100 Bioanalyzer using the High Sensitivity DNA Kit (Agilent, 5067-4626), and concentration was measured with a Qubit dsDNA HS Assay Kit (Thermofisher, Q328520). Libraries showing fragment sizes between 400 and 600 base pairs were sequenced on an Illumina NovaSeq 6000 or NextSeq 500 platform using paired-end reads.

### snRNA-Seq dataset processing

Raw sequencing data were evaluated using FastQC to measure base quality scores, sequence composition, and other standard quality metrics. The sequencing reads were processed with the Cell Ranger count pipeline to generate single-cell gene expression matrices for each sample. Malpighian tubule cells from experimental and control *Drosophila* groups were combined, and the original UMI count data were normalized and variance-stabilized using the SCTransform function in Seurat (v5.4.0). Following normalization, all samples were processed through a single workflow including scaling and clustering to maintain consistency across samples. The resulting gene expression matrices were used for downstream single-cell analyses.

### Bulk RNA sequencing of Malpighian tubules

Newly eclosed *PC^ts^ > w1118* and *PC^ts^ > yki^act^* flies were maintained at 18 °C for 2 d to allow maturation and then shifted to 29 °C for a 4 days induction period. At the end of this period, Malpighian tubules were dissected, and total RNA was extracted using TRIzol reagent. Three biological replicates were sequenced per genotype. After DNase treatment, polyadenylated RNA was enriched using oligo(dT)-coated magnetic beads and fragmented. First-strand cDNA was synthesized using random hexamers, followed by second-strand synthesis. The double-stranded cDNA was purified, end-repaired, A-tailed, and ligated to sequencing adapters. Libraries were size-selected, amplified by PCR, and assessed using an Agilent 2100 Bioanalyzer. OE Biotech (Shanghai, China) performed 150-bp paired-end sequencing.

### RNA-seq data processing and differential expression analysis

Adapters and low-quality bases were removed using fastp (v0.20.1). Reads shorter than 50 bp after trimming were discarded. Filtered reads were aligned to the Drosophila melanogaster reference genome (Release 6 plus ISO1 MT, GCF_000001215.4) using HISAT2 (v2.1.0). Reads assigned to protein-coding genes were counted using HTSeq-count (v0.11.2). Genes with zero counts across all six samples were excluded. Differential expression between genotypes was assessed from gene-level counts using DESeq2 (v1.22.2). For the primary comparison, genes with an adjusted P value below 0.05 and an absolute log₂ fold change greater than 1 were classified as differentially expressed.

### Quantitative RT-PCR

Total RNA was isolated from 30 pairs of Malpighian tubules per genotype obtained from female flies using the TRIzol reagent (Invitrogen, #15596018CN) following the manufacturer’s instructions. For each sample, complementary DNA was generated using the TransScript cDNA synthesis kit (TransScript, #AT311-03) in a 20 μL reaction volume containing 500 ng of total RNA. Quantitative real-time reverse transcription PCR was performed using HiScript III RT SuperMix (Vazyme, #R323-01) on a CFX Duet Real-Time PCR Detection System (Bio-Rad). RT-qPCR assays were conducted with gene-specific primer sets listed in SI Appendix, Table S1.. A pooled cDNA sample was serially diluted fivefold and used to generate standard curves for quantification. Gene expression analysis was carried out using three independent biological replicates and three technical replicates per sample, and transcript levels were normalized to *Dmrp49* mRNA.

### Intra-organ signaling pathway screening

A total of six screening metrics were used: ligand availability in the tumor region, receptor availability in the non-tumor region, ligand specificity in the tumor region, receptor specificity in the non-tumor region, changes in ligands in the tumor region, and changes in receptors in the non-tumor region. These metrics were calculated from the SCT-normalized expression matrix of the snRNA-Seq data, with the aim of evaluating which pathway best conformed to the expression pattern in which signals are produced in the tumor region, received in the non-tumor region, and enhanced with tumor development. For each gene, two basic measures were calculated across groups and cell types: the mean SCT expression value and the proportion of cells expressing that gene, with the latter defined as an SCT expression value greater than 0. Subsequently, values were first averaged with equal weight across cell types within a region, and then averaged with equal weight across ligand or receptor genes within the same pathway. Candidate pathways included EGFR, FGFR, Insulin, Pvr, Sevenless, Torso, Activin, BMP, Hedgehog, JAK-STAT, Notch, Wnt-TCF, Hippo, IMD, Toll, TNF-alpha, and cGAS-STING. For each pathway, only source and receiver/sensor genes were defined.

### Immunostaining and confocal microscopy

Malpighian tubules attached to the gut were dissected from adult female *Drosophila* and fixed in 4% paraformaldehyde prepared in PBS at room temperature for 15 min. Fixed tissues were incubated for 1 h in Blocking buffer (5% normal donkey serum, 0.3% Triton X-100, and 0.1% bovine serum albumin in PBS). Samples were then incubated with primary antibodies overnight at 4 °C in PBST (composed of 0.3% Triton X-100 and 0.1% BSA in PBS). The primary antibodies used were rabbit polyclonal DILP2 (45).(44) After primary antibody incubation, tissues were washed three times with PBST and incubated with 4’,6-diamidino-2-phenylindole (DAPI) at a dilution of 1:1000 and Alexa Fluor-conjugated donkey anti-rabbit secondary antibodies (Molecular Probes; 1:1000) in PBST at room temperature for 2 h. Samples were washed three times with PBST and mounted in Vectashield mounting medium (Beyotime, #P0133). Kidney stone signals were detected using the far-red fluorescence channel.

Confocal images were acquired using a Nikon Eclipse Ti2 inverted microscope system. Z-stack images consisting of 15 to 25 optical sections spanning a single epithelial layer from the apical side to the basal side were processed using NIH Fiji (ImageJ) and displayed as maximum intensity projections.

### Western blots

Twenty pairs of Malpighian tubules per genotype were dissected from female flies in PBS containing 2% protease and phosphatase inhibitor (Beyotime, P1045). The tissues were immediately lysed in 30 μL of 5× SDS sample buffer (Beyotime, #P0015L) supplemented with 5% 2-mercaptoethanol and incubated at 100 °C for 10 min. For each sample, 4 μL of lysate was loaded onto a 4–20% gradient polyacrylamide gel (ACE, #ET12420Gel) for electrophoresis, and proteins were transferred onto an Immobilon-P polyvinylidene fluoride membrane (Invitrogen, #88518). Membranes were blocked with 5% bovine serum albumin (BSA, Sigma-Aldrich, #A1933) in TBST (1× Tris-buffered saline containing 0.1% Tween-20) at room temperature for 30 min. The membranes were incubated with primary antibodies including mouse anti-tubulin (ABclonal, AC012, 1:10,000), rabbit anti-JNK (Santa Cruz, sc-7345, 1:1000), and rabbit anti–phospho-JNK (Cell Signaling Technology, #4668T, 1:1000). After washing with TBST, protein signals were detected using Omni-ECL Light Chemiluminescence reagents (Epizyme, #SQ202). Chemiluminescent images were captured using Amersham Imager 600.

## Acknowledgments

We thank Seung K Kim for providing the anti-Dilp2 antibody. J.X. is supported by the Shanghai Rising-Star Program (24QA2710200), the National Natural Science Foundation of China (32470492) and the start-up funding from Center for Excellence in Molecular Plant Sciences, Chinese Academy of Sciences and the CAS Pioneer Hundred Talents Program. N.P. is an investigator of Howard Hughes Medical Institute.

## Author Contributions

J.X. and N.P. conceptualized and designed the experiments. S.Z. and Y.R.C. performed most of the experiments. B.P.L., Q.F.L., F.Y.Y., J.W.G. and B. R. performed some fly work. Y. L. and J.S.S.L. performed single nucleus isolation and sequencing. Xu Yang, Weihang Chen, Yanhui Hu performed the bioinformatics analyses. J.X. and N.P. analyzed the data. J.X., S.Z. and Y.R.C. wrote the first draft of the paper. N.P. edited the paper. All authors discussed the results and commented on the paper.

## References

1. T. L. Rose, W. Y. Kim, Renal Cell Carcinoma: A Review. JAMA 332, 1001–1010 (2024).

2. V. Nerich et al., Clinical impact of targeted therapies in patients with metastatic clear-cell renal cell carcinoma. Onco Targets Ther. 7, 365–374 (2014).

3. B. I. Rini, S. C. Campbell, B. Escudier, Renal cell carcinoma. Lancet 373, 1119–1132 (2009).

4. R. L. Siegel, K. D. Miller, A. Jemal, Cancer Statistics, 2017. CA Cancer J. Clin. 67, 7–30 (2017).

5. H. Moch, A. L. Cubilla, P. A. Humphrey, V. E. Reuter, T. M. Ulbright, The 2016 WHO Classification of Tumours of the Urinary System and Male Genital Organs—Part A: Renal, Penile, and Testicular Tumours. Eur. Urol. 70, 93–105 (2016).

6. L. Wang et al., Effect of dietary level of vitamin E on growth performance, antioxidant ability, and resistance to *Vibrio alginolyticus* challenge in yellow drum *Nibea albiflora*. Aquaculture 507, 119–125 (2019).

7. P. Carter et al., Deletion of Lats1/2 in adult kidney epithelia leads to renal cell carcinoma. J. Clin. Invest. 131, e144108 (2021).

8. J. M. Franklin, Z. Wu, K.-L. Guan, Insights into recent findings and clinical application of YAP and TAZ in cancer. Nat. Rev. Cancer 23, 512–525 (2023).

9. F. Zanconato, M. Cordenonsi, S. Piccolo, YAP/TAZ at the Roots of Cancer. Cancer Cell 29, 783–803 (2016).

10. J. Gao et al., Renal cell carcinoma organoids for precision medicine: bridging the gap between models and patients. J. Transl. Med. 23, 1152 (2025).

11. D. H. Aggen et al., Blocking IL1 Beta Promotes Tumor Regression and Remodeling of the Myeloid Compartment in a Renal Cell Carcinoma Model: Multidimensional Analyses. Clin. Cancer Res. 27, 608–621 (2021).

12. W. Hou, Z. Ji, Generation of autochthonous mouse models of clear cell renal cell carcinoma: mouse models of renal cell carcinoma. Exp. Mol. Med. 50, 1–10 (2018).

13. E. Kleymenova et al., Susceptibility to vascular neoplasms but no increased susceptibility to renal carcinogenesis in Vhl knockout mice. Carcinogenesis 25, 309–315 (2004).

14. Y. F. Gu et al., Modeling Renal Cell Carcinoma in Mice: Bap1 and Pbrm1 Inactivation Drive Tumor Grade. Cancer Discov. 7, 900–917 (2017).

15. D. Zhang et al., Percutaneous microwave ablation or nephrectomy for VX-2 carcinoma in rabbit kidney. J. Urol. 182, 1588–1593 (2009).

16. S. Bimonte et al., Induction of VX2 para-renal carcinoma in rabbits: generation of animal model for loco-regional treatments of solid tumors. Infect. Agent Cancer 11, 62 (2016).

17. H. Weavers et al., The insect nephrocyte is a podocyte-like cell with a filtration slit diaphragm. Nature 457, 322–326 (2009).

18. F. Zhang, X. Chen, The *Drosophila* nephrocyte has a glomerular filtration system. Nat. Rev. Nephrol. 10, 491 (2014).

19. J. P. Day et al., Identification of two partners from the bacterial Kef exchanger family for the apical plasma membrane V-ATPase of Metazoa. J. Cell Sci. 121, 2612–2619 (2008).

20. B. Denholm et al., Dual origin of the renal tubules in *Drosophila*: mesodermal cells integrate and polarize to establish secretory function. Curr. Biol. 13, 1052–1057 (2003).

21. J. A. T. Dow, S. A. Davies, The Malpighian tubule: rapid insights from post-genomic biology. J. Insect Physiol. 52, 365–378 (2006).

22. A. C. Jung, B. Denholm, H. Skaer, M. Affolter, Renal tubule development in *Drosophila*: a closer look at the cellular level. J. Am. Soc. Nephrol. 16, 322–328 (2005).

23. S. H. Maddrell, B. O. Gardiner, D. E. Pilcher, S. E. Reynolds, Active transport by insect malpighian tubules of acidic dyes and of acylamides. J. Exp. Biol. 61, 357–377 (1974).

24. E. Ruiz-Sanchez, M. J. O’Donnell, Effects of chronic exposure to dietary salicylate on elimination and renal excretion of salicylate by *Drosophila melanogaster* larvae. J. Exp. Biol. 210, 2464–2471 (2007).

25. J. Wang et al., Function-informed transcriptome analysis of *Drosophila* renal tubule. Genome Biol. 5, R69 (2004).

26. J. A. T. Dow, M. Simons, M. F. Romero, *Drosophila melanogaster*: a simple genetic model of kidney structure, function and disease. Nat. Rev. Nephrol. 18, 417–434 (2022).

27. J. Xu et al., Transcriptional and functional motifs defining renal function revealed by single-nucleus RNA sequencing. Proc. Natl. Acad. Sci. U.S.A. 119, e2203179119 (2022).

28. T. C. Hsi, K. L. Ong, J. J. Sepers, J. Kim, D. Bilder, Systemic coagulopathy promotes host lethality in a new *Drosophila* tumor model. Curr. Biol. 33, 3002–3010.e3006 (2023).

29. Y. Kwon et al., Systemic organ wasting induced by localized expression of the secreted insulin/IGF antagonist ImpL2. Dev. Cell 33, 36–46 (2015).

30. M. Tipping, N. Perrimon, *Drosophila* as a model for context-dependent tumorigenesis. J. Cell Physiol. 229, 27–33 (2014).

31. W. Song et al., Tumor-Derived Ligands Trigger Tumor Growth and Host Wasting via Differential MEK Activation. Dev. Cell 48, 277–286.e276 (2019).

32. G. Ding et al., Coordination of tumor growth and host wasting by tumor-derived Upd3. Cell Rep. 36, 109553 (2021).

33. Y. Chen et al., Renal NF-kappaB activation impairs uric acid homeostasis to promote tumor-associated mortality independent of wasting. Immunity 55, 1594–1608.e1596 (2022).

34. J. Xu et al., Mechanistic characterization of a *Drosophila* model of paraneoplastic nephrotic syndrome. Nat. Commun. 15, 1241 (2024).

35. X. Li, S. Rommelaere, S. Kondo, B. Lemaitre, Renal Purge of Hemolymphatic Lipids Prevents the Accumulation of ROS-Induced Inflammatory Oxidized Lipids and Protects *Drosophila* from Tissue Damage. Immunity 52, 374–387.e376 (2020).

36. P. Cabrero et al., Specialized stellate cells offer a privileged route for rapid water flux in *Drosophila* renal tubule. Proc. Natl. Acad. Sci. U.S.A. 117, 1779–1787 (2020).

37. D. Feingold et al., secCl is a cys-loop ion channel necessary for the chloride conductance that mediates hormone-induced fluid secretion in *Drosophila*. Sci. Rep. 9, 7464 (2019).

38. C. Wang, A. C. Spradling, An abundant quiescent stem cell population in *Drosophila* Malpighian tubules protects principal cells from kidney stones. eLife 9, e54096 (2020).

39. A. Figueroa-Clarevega, D. Bilder, Malignant *Drosophila* Tumors Interrupt Insulin Signaling to Induce Cachexia-like Wasting. Dev. Cell 33, 47–55 (2015).

40. H. Newton et al., Systemic muscle wasting and coordinated tumour response drive tumourigenesis. Nat. Commun. 11, 4653 (2020).

41. P. Saavedra et al., REPTOR and CREBRF encode key regulators of muscle energy metabolism. Nat. Commun. 14, 4943 (2023).

42. J. Holcombe, H. Weavers, Functional-metabolic coupling in distinct renal cell types coordinates organ-wide physiology and delays premature ageing. Nat. Commun. 14, 8405 (2023).

43. A. C. Ghosh, M. B. O’Connor, Systemic Activin signaling independently regulates sugar homeostasis, cellular metabolism, and pH balance in *Drosophila melanogaster*. Proc. Natl. Acad. Sci. U.S.A. 111, 5729–5734 (2014).

44. J. N. Schellinger, A. R. Rodan, Use of the Ramsay Assay to Measure Fluid Secretion and Ion Flux Rates in the *Drosophila melanogaster* Malpighian Tubule. J. Vis. Exp. 10.3791/53144, 53144 (2015).

45. S. Park et al., A Genetic Strategy to Measure Circulating *Drosophila* Insulin Reveals Genes Regulating Insulin Production and Secretion. PLoS Genet. 10, e1004555 (2014).

